# Hawaiian bobtail squid symbiont, *Leisingera* sp. ANG-M7, uses a “combined arms” strategy to overcome competitor resistance

**DOI:** 10.64898/2026.12.16.774642

**Authors:** Andrea M. Suria, Dani Zarate, Yuzhou Chen, Kylie Showalter, Klodia Badal, Andrew J. Inamdar, Spencer V. Nyholm, Alecia N. Septer

## Abstract

Diffusible and contact-dependent interbacterial killing mechanisms have been described in numerous beneficial and pathogenic bacteria, underscoring their utility in competition for host sites. Yet little is known about why some bacteria have evolved to encode a combination of short- and long-distance weapons. To answer this question, we used a beneficial symbiont of the Hawaiian bobtail squid reproductive gland, *Leisingera* sp. ANG-M7, which encodes two Type VI Secretion Systems (T6SSs) and an uncharacterized diffusible killing mechanism. These killing mechanisms were tested independently against a natural competitor, *Leisingera* sp. ANG-DT. A transposon screen was used to identify the genetic determinants of diffusible killing, along with isolation of a spontaneous resistant ANG-DT mutant. Essential T6SS structural components were then disrupted in an ANG-M7 mutant deficient in diffusible killing. We found that when the resistant ANG-DT competitor was no longer killed by the diffusible mechanism, ANG-M7 was still able to kill ANG-DT in mixed co-culture spots where cells are in physical contact. This contact-dependent killing required the ANG-M7 T6SS cluster 2 (T6SS2), which is encoded on a plasmid only found in two other sequenced *Leisingera* isolates, suggesting this T6SS2 was more recently acquired through horizontal gene transfer. Together, these results reveal a model for why a “combined arms” strategy may be advantageous during interbacterial competition. When resistant mutants of a competitor population survive an attack by a diffusible killing mechanism, the T6SS weapon is still effective at eliminating the opponent. Thus, bacteria may accumulate multiple weapons through eco-evolutionary dynamics to ensure victory in battle.

**Significance Statement:** Diffusible antimicrobials are widespread in bacteria and represent a mechanism for interbacterial competition and a reservoir for potential therapeutics. However, one disadvantage of antibiotics is the emergence of resistant mutants in target populations. Here, we describe how a beneficial symbiont has overcome this challenge. *Leisingera* sp. ANG-M7, a member of the abundant Roseobacter clade of marine bacteria, uses its T6SS to eliminate a natural competitor that developed resistance to its diffusible killing mechanism. By acquiring a second weapon that requires a different resistance mechanism, bacteria like ANG-M7 can evolve battle strategies akin to “combined arms” tactics observed in human warfare. Thus, the evolution of such interbacterial killing strategies can inform how we treat infections and manipulate microbial communities in dysbiosis.

## Introduction

The majority of bacteria live in environments that require competition for survival (1, 2). Competition can occur through exploitive methods, by using up space and resources, or interference methods, where competitor growth is inhibited by specialized metabolites (3). Bacteria have evolved a vast array of interference competition mechanisms, broadly divided by their range of use. Close-range, contact-dependent weapons include the type VI secretion systems (T6SSs) (4) and contact-dependent inhibition (CDI) systems (5), which deliver toxins directly into neighboring cells. Long-range, diffusible weapons include antimicrobials like bacteriocins (6) and nonribosomal peptides (7), which are secreted into the surrounding environment.

It was recently proposed that bacteria have evolved to maintain multiple types of competitive weapons because they serve different functions in different ecological conditions (8). These experiments with the model pathogen, *Pseudomonas aeruginosa*, show that close-range weapons provide an advantage during invasion scenarios, when the attacker is at low cell density. Long-range weapons require time to build up in the environment and are more effective in defensive scenarios where the producer is relatively abundant. When tested together, both weapons did show an additive competitive advantage in *P. aeruginosa.* Alternatively, bacterial populations with both long and short range interbacterial weapons may have evolved a strategy similar to the “combined arms” concept observed in human warfare, where “one system must be used to compensate for the weaknesses of others” (9). Further studies of the eco-evo dynamics of competitive weapons require models where these ecological conditions, such as cell density, are naturally constrained.

Host-associated microbial communities offer compelling systems in which to study co-evolution of microbial weapons. Within a host, symbionts face high cell densities and spatially constrained colonization sites that encourage competition between strains with overlapping metabolic requirements (1, 10). Interference competition is one factor that determines which strains successfully colonize the host and can impact host health outcomes. Symbiotic bacteria use the T6SS to outcompete competitors during colonization of the Hawaiian bobtail squid light organ (11), the honeybee gut (12), and the mammalian gut (13), where exclusion of pathogenic competitors can prevent colitis. Diffusible weapons also benefit symbionts in colonization, such as antimicrobial protein production by *Bacteroidales* in the mammalian gut (14) and trifolitoxin production by *Rhizobium etli* in root nodules (15). Despite many host-associated bacteria possessing both contact-dependent and diffusible mechanisms, these weapons are often studied in isolation, and rarely are both studied in the same organism against ecologically relevant targets.

The accessory nidamental gland (ANG), a reproductive gland of female Hawaiian bobtail squid, *Euprymna scolopes*, provides a natural system to study competitive mechanisms in a host. In contrast to the *E. scolopes* light organ symbiosis, which houses one symbiotic species, *Vibrio fischeri*, the ANG is colonized by dozens of species from four major taxa: Alphaproteobacteria, Verrucomicrobia, Flavobacteriia, and Gammaproteobacteria (16–18). The ANG microbiome is environmentally acquired (19, 20) and maintained within dozens of epithelium-lined tubules (16, 21). During egg-laying, female squid deposit these bacteria into jelly layers that surround the yolk sac and embryo, where they protect the eggs from biofouling during development (22).

Fluorescence *in situ* hybridization has shown that the majority of ANG tubules are dominated by a single taxa, with mixed tubules rarely observed (16, 21). This spatial partitioning suggests that ANG symbionts may compete during tubule colonization, as has been observed during light organ crypt colonization (11). Competition to maintain tubule dominance may also occur after females lay an egg clutch. During oviposition, ANG tubule contents are expelled at a convergence point and mixed with egg jelly (21), creating an opportunity for symbionts from one tubule to potentially enter another emptied tubule. As well, an adult female can lay several clutches in her lifetime, providing multiple chances for tubule mixing to occur. Little is known about how the symbionts interact once inside the deposited jelly over the course of egg development. These events over a squid’s lifetime create repeated opportunities to observe interbacterial competition.

Here, we competed ANG symbionts and developed genetic tools to manipulate both short- and long-range weapons to determine their combined roles in competition. Screening ANG symbionts *in vitro*, we predominantly observed intergenus competition, with the exception of *Leisingera* sp. ANG-M7 inhibiting *Leisingera* sp. ANG-DT. We combined transposon mutagenesis and targeted disruption of T6SS structural genes in ANG-M7 to separate effects of diffusible and contact-dependent killing. We show that when the natural competitor, ANG-DT, evolved resistance to ANG-M7’s diffusible killing mechanism, a plasmid-encoded T6SS2 cluster still remained lethal. These results suggest that deploying weapons with complementary ranges, or a “combined arms” strategy, can secure competitive advantage even when an opponent develops resistance to one weapon.

## Results

### ANG symbionts either coexist or inhibit each other during *in vitro* coculture

To determine if *E. scolopes* ANG symbionts compete *in vitro*, strains were screened in a zone of inhibition (ZOI) assay. All strains were competed against each other as either the target strain (lawn) or the test strain (colony on lawn). Intergenus inhibition of *Muricauda* sp. ANG21 (0.22-0.53 cm ZOI), *Ruegeria* sp. ANG-S4 (0.23-0.67 cm ZOI), and *Ruegeria* sp. ANG-R (0.23 cm ZOI) was observed by various strains of *Leisingera*, *Ruegeria*, and *Tateyamaria* isolates **(Table S1).** Of the 168 pairs tested, only one instance of intragenus inhibition was observed: *Leisingera* sp. ANG-M7 inhibited *Leisingera* sp. ANG-DT **(Table S1)**. Since ANG-M7 also demonstrated the largest ZOI (1.03 ± 0.15 cm) this pair was chosen for further testing using an ANG-DT strain carrying an antibiotic resistant and mCherry fluorescent plasmid, pGS002. Cell-free spent media from ANG-M7 culture did not have the same inhibitory activity as cell culture in a ZOI assay against ANG-DT pGS002 **(Figure 1a)**, similar to results of *Leisingera* sp. ANG1 grown with ANG-DT pGS002 or ANG-DT pGS002 grown with the wild type (WT) version of itself.

**Figure 1.**
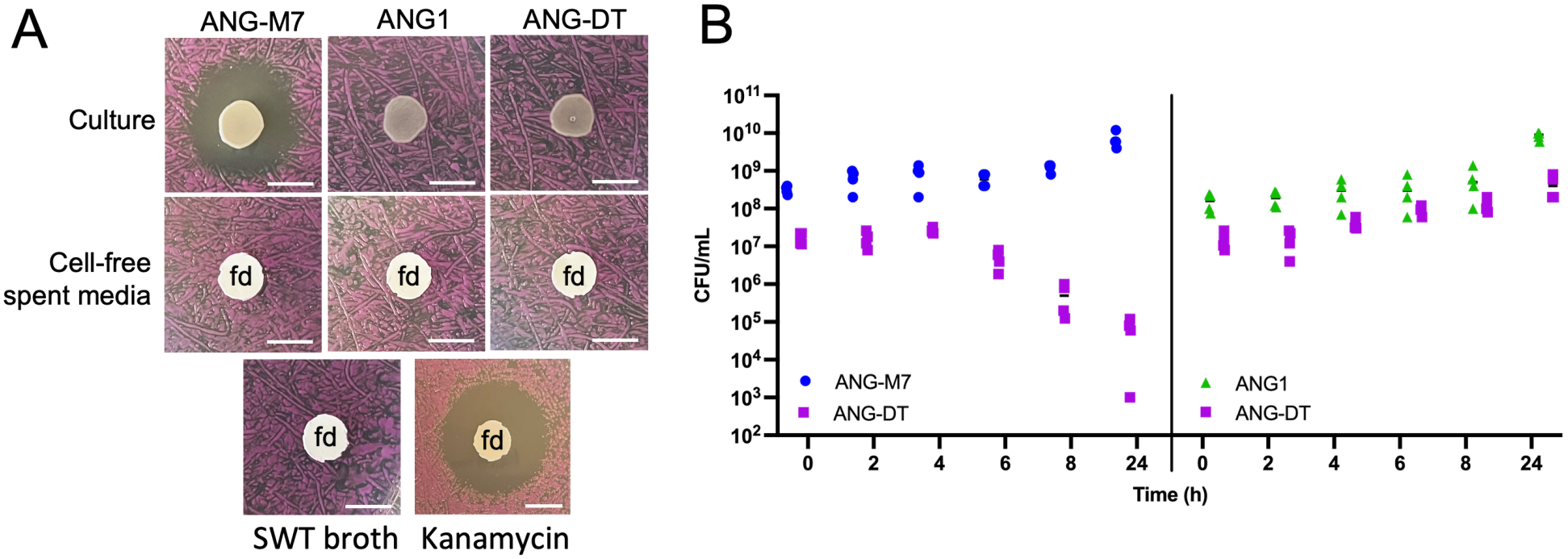
*Leisingera* ANG symbionts either coexist or inhibit each other in coculture. **(A)** Zone of inhibition assays performed on Seawater tryptone (SWT) plates with wild type *Leisingera* sp. ANG-M7, *Leisingera* sp. ANG1, and *Leisingera* sp. ANG-DT cultures (top row) or cell-free supernatants on filter discs (fd) (middle row) spotted on the target lawn, mCherry-tagged *Leisingera* sp. ANG-DT pGS002, imaged after 24 h at 28°C. SWT broth and kanamycin (10 mg/ml) were applied to filter discs as controls (bottom row). Representative images from at least three independent trials. Scale bars, 7 mm. **(B)** CFUs/mL of either ANG-M7 (blue circles) or ANG1 (green triangles) in liquid SWT coculture with ANG-DT (purple squares) sampled over 24 h. Limit of detection is 10^2^ CFUs/mL.

A liquid coculture assay demonstrated that ANG-M7 not only inhibits growth of ANG-DT, as observed in the ZOI assay, but actively kills ANG-DT cells over time **(Figure 1b)**. Differentially tagged ANG-M7 (Kan^R^) and ANG-DT (Gen^R^) strains were used to determine colony forming units (CFUs) over 24 h. ANG-DT CFUs began to decrease at around 6 h of incubation with ANG-M7, but increased when grown with the non-inhibitory strain, *Leisingera* sp. ANG1. The delay in killing of ANG-DT may indicate that ANG-M7 needed to reach a sufficient cell density to either express or accumulate the diffusible killing mechanism. ANG-M7’s killing activity in liquid was not impacted by the type of antibiotic resistance gene used for CFU determination, as a tag swap resulted in the same outcome **(Figure S1a)**. In addition, neither ANG-M7 nor ANG-DT were observed to inhibit their own cells in liquid coculture **(Figure S1b)**.

The diffusible killing mechanism demonstrated by ANG-M7 did not require prior contact with ANG-DT to initiate production. When an ANG-M7 colony was spotted at the same time as an ANG-DT colony in close proximity the diffusible mechanism still inhibits growth in the portion of the ANG-DT colony closest to ANG-M7 **(Figure 2a)**. When the ANG-M7 colony was spotted first and allowed to grow for 24 h prior to spotting the ANG-DT colony in close proximity there is stronger inhibition of ANG-DT colony growth **(Figure 2b)**. Notably, a few ANG-DT cells developed spontaneous resistance to ANG-M7’s diffusible killing mechanism in this assay. When one of the resistant ANG-DT colonies, AMS134 **(Figure 2c),** was isolated and competed against ANG-M7 in the ZOI assay, it was completely resistant and showed no ZOI **(Figure 2d)**. This strain was saved for use in further assays described below.

**Figure 2.**
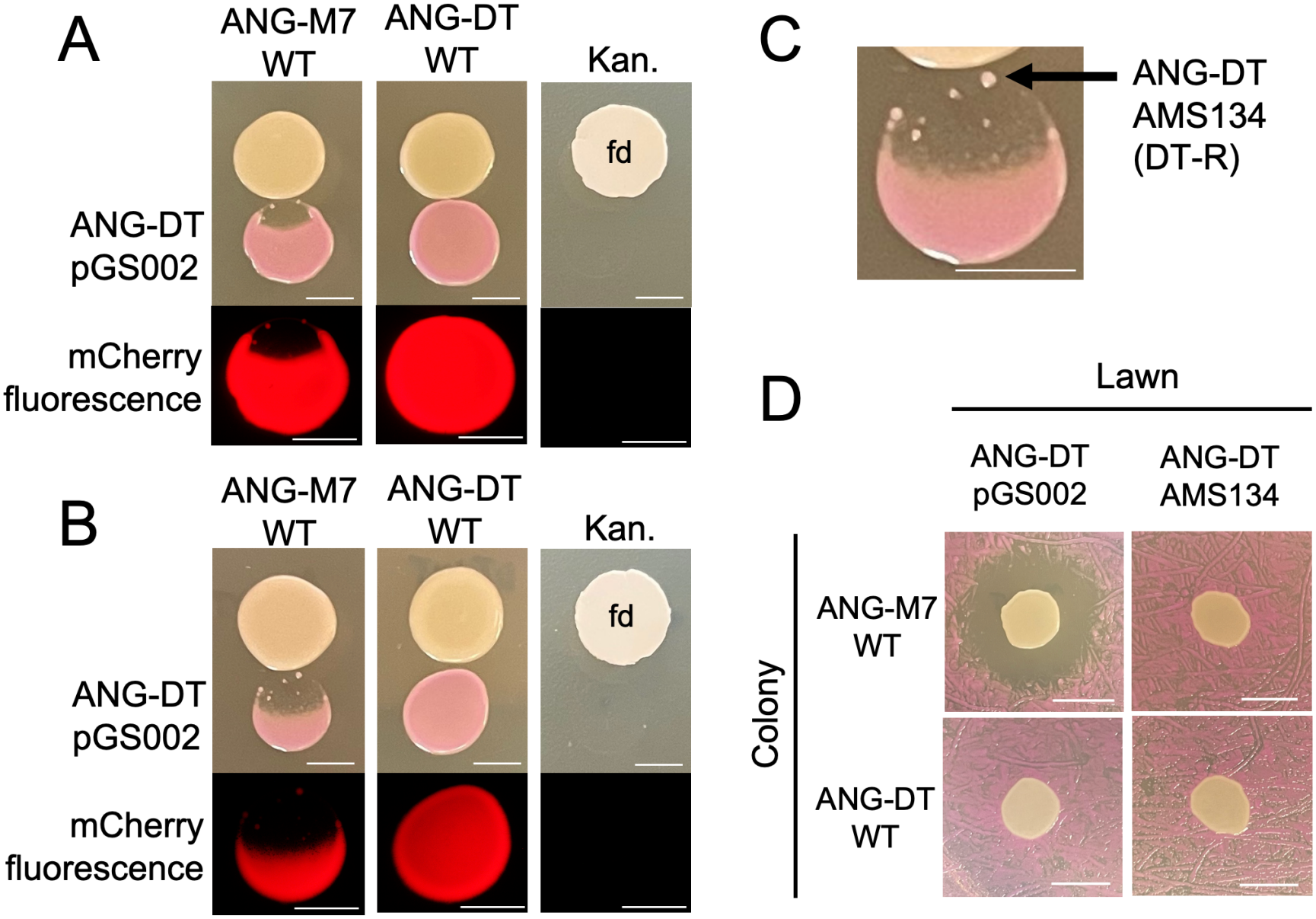
Diffusible killing by ANG-M7 does not require contact with ANG-DT and is susceptible to spontaneous resistance. Either ANG-M7 WT or ANG-DT WT was spotted on SWT agar plates at the same time **(A)** or 24 h prior **(B)** to spotting ANG-DT pGS002 in close proximity. Plates were imaged after 72 h. Kanamycin (50 mg/ml) was spotted on a filter disc (fd) to demonstrate complete inhibition of ANG-DT pGS002 when spotted at the same time or 24 h prior. **(C)** A spontaneous resistant ANG-DT pGS002 colony, AMS134 (DT-R), was isolated for further testing. **(D)** ANG-DT AMS134 lawn is resistant to inhibition by ANG-M7 in a zone of inhibition assay. Scale bars A,B,C, 3.5 mm; D, 8 mm.

### Both compatible and incompatible *Leisingera* strains share highly similar predicted antimicrobial biosynthetic gene clusters

To predict the genetic differences responsible for ANG-M7’s inhibitory activity compared to a non-inhibitory strain, ANG1, and the target, ANG-DT, all three genomes were screened using antiSMASH to detect potential antimicrobial biosynthetic gene clusters (BGCs). A previous phylogenetic study found that *Leisingera* sp. ANG-M7 is a different, novel species from *Leisingera* sp. ANG1 and ANG-DT, and that ANG1 and ANG-DT are likely the same species (23). Thus, we hypothesized that ANG-M7 may possess different secondary metabolite BGCs than ANG1 and ANG-DT. Ten secondary metabolite BGCs, from seven different classes, were predicted in ANG-M7 **(Table S2)**, including many with the potential to produce antimicrobial compounds, such as ribosomally synthesized and post-translationally modified peptides (RiPP), a Type I polyketide synthase (T1-PKS), and a betalactone. Contrary to our hypothesis, almost all of the BGCs detected in ANG-M7 had high similarity to BGCs predicted in both ANG1 and ANG-DT **(Table S2)**. The only exceptions were three additional homoserine lactones that were only predicted in ANG-M7. Due to the high similarity of predicted secondary metabolites between the inhibitory and non-inhibitory strains, a random transposon mutagenesis approach was taken to identify the genes required for ANG-M7’s diffusible killing activity.

### Transposon screen identifies seven *Leisingera* sp. ANG-M7 mutants with significantly decreased diffusible killing activity against *Leisingera* sp. ANG-DT *in vitro*

Since ANG-M7’s ability to kill ANG-DT can occur on both solid surfaces and in liquid cocultures, a high-throughput screen was developed using an initial 96-well plate liquid coculture step followed by a ZOI assay (**Figure 3a**). A mini-Tn5 transposon was used to generate random mutations in ANG-M7. A total of 7,065 mutants were tested in the initial liquid coculture against ANG-DT pGS002. Using mCherry fluorescence as a proxy for ANG-DT pGS002 growth, mutant coculture wells that had fluorescence similar to the ANG-DT WT coculture well (≥70% of control fluorescence; example well B3 in **Figure 3a**) were selected for further testing. To ensure that loss of killing activity was not simply due to severe growth defects, ANG-M7 transposon mutants with a low OD600 in the initial inoculum (OD600 = <1.0, example well B1 in **Figure 3a**) were excluded from further testing. These cutoffs resulted in 400 mutants moving to the ZOI assay. Ultimately, seven mutants were found to have significantly smaller zones of inhibition (0.1±0.06 cm to 0.49±0.19 cm) than ANG-M7 WT (0.93±0.22 cm, p<0.0001) **(Figure 3b,c)**. Although these mutants did have slower growth rates than ANG-M7 WT, all strains were able to enter stationary phase and achieve a similar OD600 by 48 h **(Figure S2)**, the time at which ZOI results were measured.

**Figure 3.**
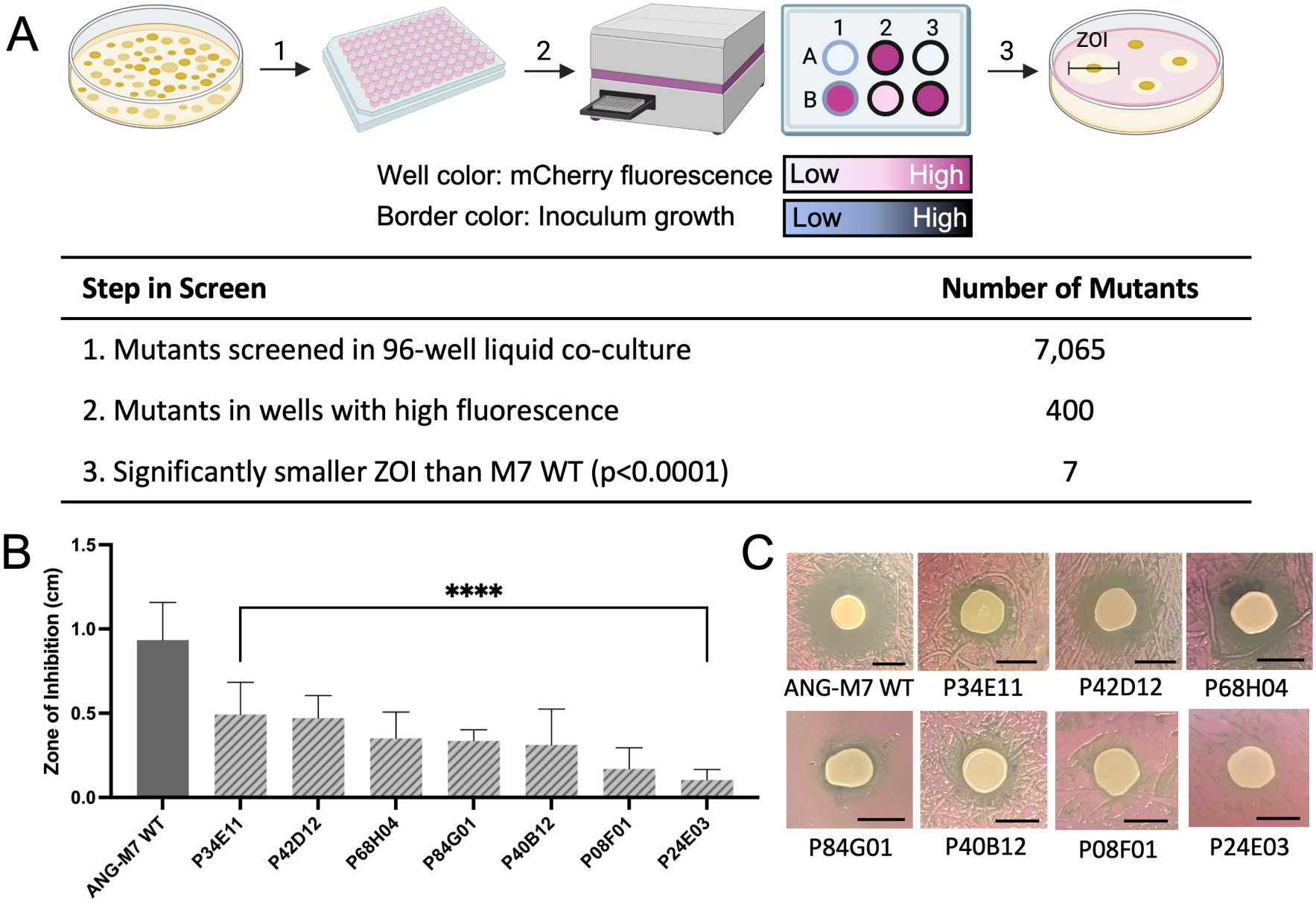
ANG-M7 transposon mutants have significantly reduced abilities to inhibit ANG-DT. **(A)** Diagram of the ANG-M7 transposon mutant screen: (1) transposon mutants were mixed in liquid coculture with *Leisingera* sp. ANG-DT pGS002 in 96-well plates for 24 h, (2) mCherry fluorescence was measured, and (3) mutants with >70% of control ANG-DT fluorescence were screened in a zone of inhibition (ZOI) assay. In the sample 96-well plate, gradient of pink (center) indicates mCherry fluorescence and gradient of gray (ring) indicates the initial growth of the mutant inoculum via OD_600_. Well A1 represents a blank and all other wells are cocultures of ANG-DT pGS002 with: well A2, ANG-DT WT; A3, ANG-M7 WT; B1, ANG-M7 Tn5 mutant with a growth defect that did not inhibit ANG-DT; B2, ANG-M7 Tn5 mutant with no growth defect and can still inhibit ANG-DT; and B3, ANG-M7 Tn5 mutant with no growth defect and no inhibition of ANG-DT. Fluorescence of all wells was compared to fluorescence in the A2 control well to determine cut-offs. Well B3 represents a mutant of interest that was further characterized. Table shows the number of mutants that passed each step in the screen. **(B)** ANG-M7 transposon mutants with significantly smaller (p < 0.0001) ZOI against ANG-DT pGS002 compared to ANG-M7 WT. **(C)** Representative images of ANG-M7 transposon mutants grown on ANG-DT pGS002 lawns in ZOI assay. Scale bars, 5 mm. Panel A created with BioRender.com.

The seven transposon mutants had disruptions spread across six different genomic regions that do not appear to act in a single metabolic pathway **(Table 1)**. The two mutants with the smallest ZOI, P24E03 and P08F01, had disruptions in or immediately before the adenosylhomocysteinase gene, *ahcY*, predicted to act in cysteine and methionine metabolism. The other five mutants had disruptions in genes with predicted functions related to stringent response and purine metabolism (P40B12); metabolism of carbohydrates, amino acids, and cofactors (P84G01); two-component signal transduction (P34E11); and in the 23S rRNA large subunit (P42D12). Notably, none of these mutants had a disruption in any of the secondary metabolite BGCs predicted by antiSMASH **(Table S2)**.

**Table 1.** Transposon insertion sites in *Leisingera* sp. ANG-M7 mutants.

| **Strain ID** | **Insertion Site (bp) on Chromosome** | **Insertion Site Description** | **KEGG ID** |
|---|---|---|---|
| P24E03 | 622,606 | Adenosylhomocysteinase, AhcY | K01251 |
| P08F01 | 623,985 | Intergenic region before adenosylhomocysteinase, AhcY | NA |
| P40B12 | 131,665 | Bifunctional (p)ppGpp synthetase/guanosine-3',5'-bis(diphosphate) 3'-pyrophosphohydrolase | K01139 |
| P84G01 | 3,931,976 | NAD-dependent succinate-semialdehyde dehydrogenase | K00135 |
| P68H04 | 3,531,874 | ABC transporter substrate-binding protein | K02016 |
| P42D12 | 3,575,560 | 23S rRNA large subunit | K01980 |
| P34E11 | 2,394,380 | Sigma-54 dependent transcriptional regulator / C4-dicarboxylate transport transcriptional regulator, DctD | K10126 |

### Mutant transcriptomes share up-regulation of a predicted TRAP transporter

Since the disrupted genes in P24E03, P08F01, and P40B12 may be involved in gene regulation, the transcriptomes were sequenced to determine which regulatory or metabolic pathways may be impacted. We were particularly interested in any shared differentially expressed genes between all three mutants to determine if one pathway or multiple different pathways were related to loss of killing activity. As predicted due to the close proximity of transposon insertion sites in P24E03 and P08F01, their transcriptomic profiles were highly similar **(Figure 4a)**. Since the stringent response has been shown to regulate expression of many genes, we predicted P40B12 would have the largest change in transcriptional response compared to ANG-M7 WT. P40B12 had the most significantly differentially expressed genes, 511, compared ANG-M7 WT **(Figure 4b, Dataset 1)**. Significantly enriched pathways that were impacted in P40B12 included signal transduction and flagellar assembly. P40B12 also had two LuxR family transcriptional regulators that were significantly down-regulated compared to ANG-M7 WT (RA26_RS03645 = -12.78 log fold change and RA26_RS22170 = -1.21 log fold change; **Dataset 1**) and an HSL reporter assay did indicate it produced significantly less homoserine lactones compared to ANG-M7 WT (p < 0.0001, **Figure S3**).

**Figure 4.**
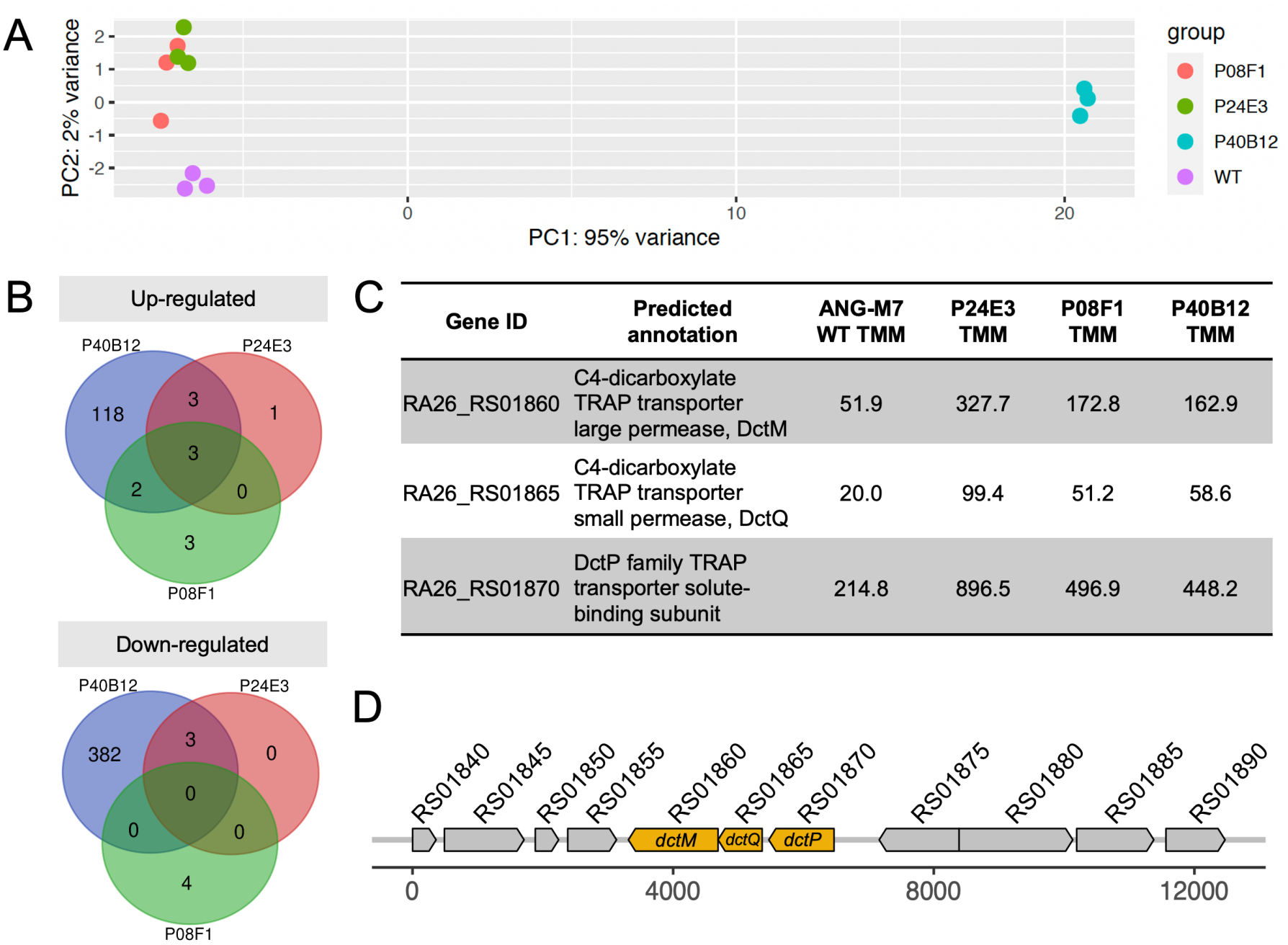
TRAP transporter is differentially expressed in three transposon mutants compared to ANG-M7 WT. **(A)** PCA of transcriptomes of ANG-M7 WT and transposon mutants P24E03, P08F01, and P40B12 grown in liquid cultures. **(B)** Venn diagram of number of overlapping significantly up-regulated or down-regulated genes in three transposon mutants compared to ANG-M7 WT. **(C)** TMM normalized expression values of genes that were up-regulated in all three mutants. **(D)** Operon diagram shows the genomic location of the three up-regulated genes in yellow. Diagram is drawn to scale in base pairs with ANG-M7 gene IDs above each gene. Description of gene IDs: RA26_RS01840, SUF system Fe-S cluster assembly protein; RA26_RS01845, glycerophosphodiester phosphodiesterase family protein; RA26_RS01850, HesB/IscA, Iron-sulfur cluster assembly accessory protein; RA26_RS01855, TpiA, triose-phosphate isomerase activity; RA26_RS01860, C4-dicarboxylate TRAP transporter large permease; RA26_RS01865, C4-dicarboxylate TRAP transporter small permease; RA26_RS01870, DctP family TRAP transporter solute-binding subunit; RA26_RS01875, Sigma-54 transcriptional regulator; RA26_RS01880, ATP-binding protein; RA26_RS01885, cytochrome P450; RA26_RS01890, LysR substrate-binding domain-containing protein.

The only genes that were up-regulated in all three transposon mutants were those required for expressing a predicted C4-dicarboxylate TRAP transporter. These genes included the C4-dicarboxylate small permease, *dctQ*; large permease, *dctM*; and solute-binding subunit, *dctP* **(Figure 4c, Dataset 1)**. No down-regulated genes were common between the three mutants **(Figure 4b)**. The TRAP transporter genes are surrounded by genes for iron-sulfur cluster assembly, transcriptional regulation, and central metabolism **(Figure 4d)**. This operon contains a sigma-54 transcriptional regulator (RS01875), which may regulate expression of *dctPQM*. While the mutant P34E11 has a transposon insertion in a different sigma-54 transcriptional regulator, *dctD* (RS00495), these two sigma-54 regulators only share 33% amino acid identity (E-value: 5 x 10^-72^; 98% query cover) and are likely regulating different genes. C4-dicarboxylate TRAP transporters have been shown to uptake malate, succinate, and fumarate (24, 25), sugars that are intermediates of the tricarboxylic acid (TCA) cycle. Up-regulation of this transporter may increase nutrient uptake, altering central metabolism flux and potentially redirecting intermediates away from secondary metabolite biosynthesis, which may decrease the diffusible killing activity.

### The ANG-M7 diffusible killing mutant, P24E03, still retains contact-dependent inhibition of ANG-DT

While the ANG-M7 transposon screen captured mutants deficient in indirect, diffusible killing of ANG-DT, we were also interested in testing for contact-dependent killing, which may be active in the densely packed tubules of the squid ANG (26). The mutant with the lowest ZOI activity, P24E03, was tagged with mCherry (pGS002) and mixed 1:1 in liquid medium with GFP-tagged ANG-DT (pAMS006) and then spotted on the surface of an ANG-DT pAMS006 lawn, which enables imaging both diffusible inhibition (ZOI around coculture colony) and contact-dependent killing (within coculture colony). In this assay, ANG-M7 pGS002 completely inhibits ANG-DT pAMS006 in both the zone and coculture colony **(Figure 5a)**. In comparison, ANG-DT pAMS006 grows in both the coculture colony with ANG-DT pGS002 and in the lawn surrounding the colony **(Figure 5b)**, indicating no inhibition. While the mutant P24E03 no longer inhibits ANG-DT in a diffusible manner, it still inhibited growth of ANG-DT in the coculture colony **(Figure 5c)**, suggesting that a contact-dependent killing mechanism still remained active.

**Figure 5.**
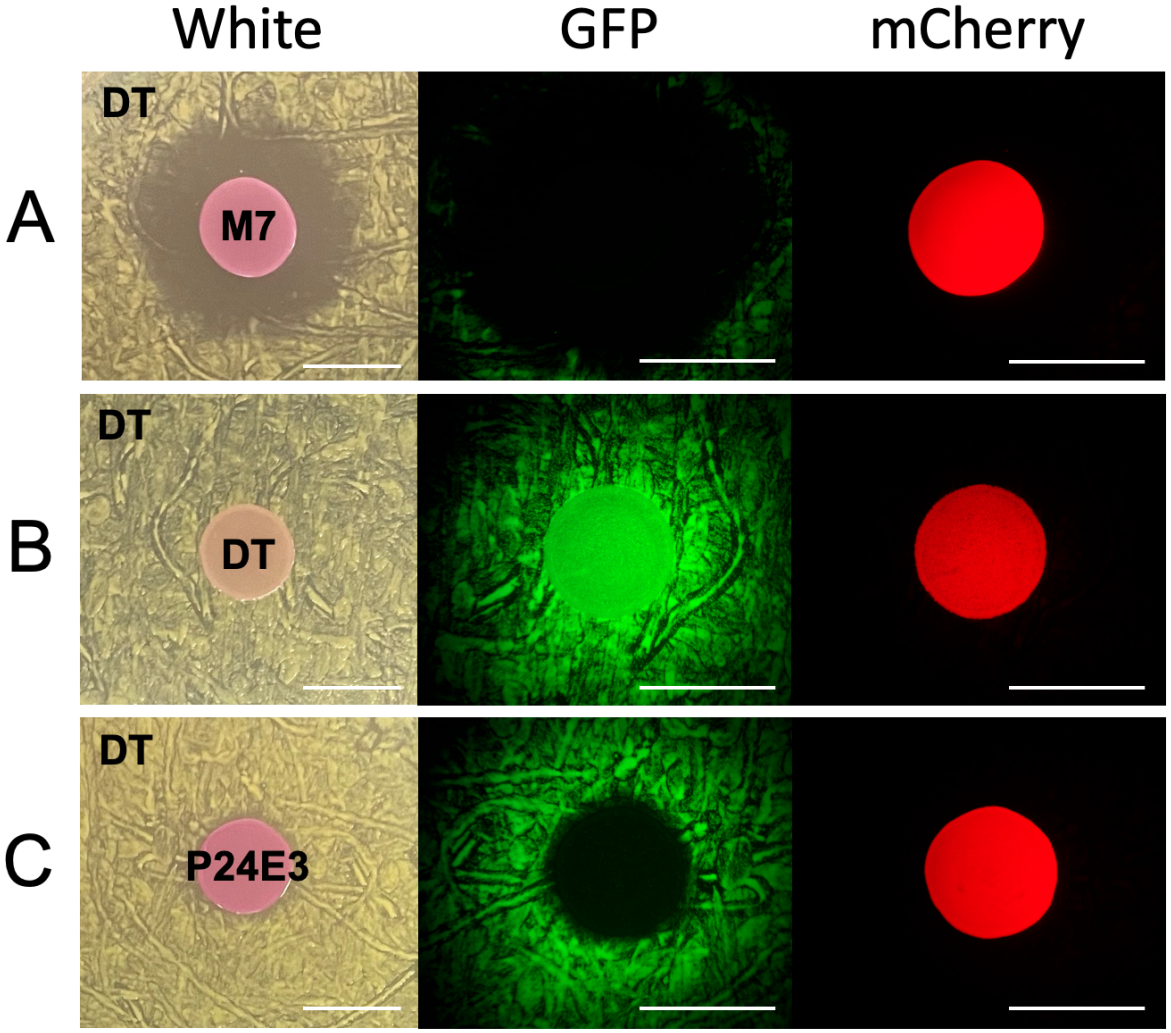
Diffusible mutant P24E03 still inhibits ANG-DT in direct contact. The following mCherry-tagged strains were combined in a 1:1 ratio with GFP-tagged ANG-DT pAMS006 and spotted on a lawn of ANG-DT pAMS006: **(A)** ANG-M7 pGS002, **(B)** ANG-DT pGS002, and **(C)** P24E03 pGS002. Plates were imaged with white light and fluorescence to visualize the two mixed strains (pAMS006 = GFP, pGS002 = mCherry) after 48 h. Representative images from three experimental replicates. Scale bars, 8 mm.

### The T6SS2 of ANG-M7 is required for contact-dependent killing of ANG-DT

A previous study found that *Leisingera* sp. ANG-M7 has two type VI secretion systems (T6SSs): a complete T6SS1 cluster, which is similar to T6SSs found in *Leisingera* sp. ANG1 and ANG-DT, and a partial T6SS2 cluster, which is absent in all but one other ANG isolate genome, *Leisingera* sp. JC1 (27). Here, we resequenced the ANG-M7 WT genome to obtain a complete assembly and found the previous T6SS2 cluster was cut-off on the end of a contig. Our new assembly found that the T6SS2 cluster is complete with 12 of the 13 core structural T6SS genes (missing *tssJ*, which encodes a membrane-associated protein in Gammaproteobacteria (28) **(Figure S4)**, instead of the previously reported nine genes (27). Additionally, the T6SS2 cluster is located on a plasmid that is found in more distantly related marine Alphaproteobacteria from the orders Hyphomicrobiales and Rhodobacterales, isolated from the Pacific, Atlantic, Indian, and Arctic Oceans **(Figure S4)**. Thus, we hypothesized that one of ANG-M7’s T6SSs, which appears to be a recent acquisition, may be involved in contact-dependent killing of ANG-DT.

Independent disruptions were made in two core structural genes of the ANG-M7 T6SS baseplate: *tssM* of the T6SS1, and *tssF* of the T6SS2. These mutations were made in the diffusible deficient P24E03 background. To fully separate the effects of the diffusible killing and contact-dependent killing, the mCherry-tagged, diffusible resistant ANG-DT mutant, AMS134, or DT-R **(Figure 2c)**, was used as the target strain in contact-dependent coculture colonies. To test the function of ANG-M7’s T6SSs, the parent strain (P24E03) and T6SS mutants were coincubated with tagged DT-R on agar plates and imaged for red fluorescence (DT-R) **(Figure 6a)** and CFUs were recovered at 0 and 24 h **(Figure 6b)** to quantify the log relative competitive index (RCI) **(Figure 6a)**. When ANG-M7 strains with intact T6SSs (WT or P24E03) were mixed with DT-R, growth of DT-R was significantly inhibited after 24 h **(Figure 6b**, ANG-M7 WT p=0.003, P24E03 p=0.0007). The average log RCI of 1.6 ± 0.54 for ANG-M7 WT and 1.36 ± 0.18 for P24E3 indicate that the ANG-M7 strains are actively outcompeting DT-R. Interestingly, disrupting the T6SS1 of P24E03 lead to stronger inhibition than the P24E03 parent. The T6SS1 mutant had a log RCI of 2.74 ± 0.39 and decreased recoverable DT-R CFUs by several orders of magnitude, resulting in minimal visual detection of DT-R in the coincubation spots after 24 h **(Figure 6**, p<0.0001). However, disrupting the T6SS2 of P24E03 lead to a complete loss of inhibition against DT-R with an average log RCI of 0.05 ± 0.34, indicating there is no competition between the strains, similar to what was observed when DT-R was coincubated with its ANG-DT parent **(Figure 6)**. Taken together, these findings indicate that ANG-M7 encodes two killing mechanisms: a long-range diffusible mechanism and a short-range, contact-dependent weapon that can still kill a competitor that has developed resistance against the diffusible mechanism.

**Figure 6.**
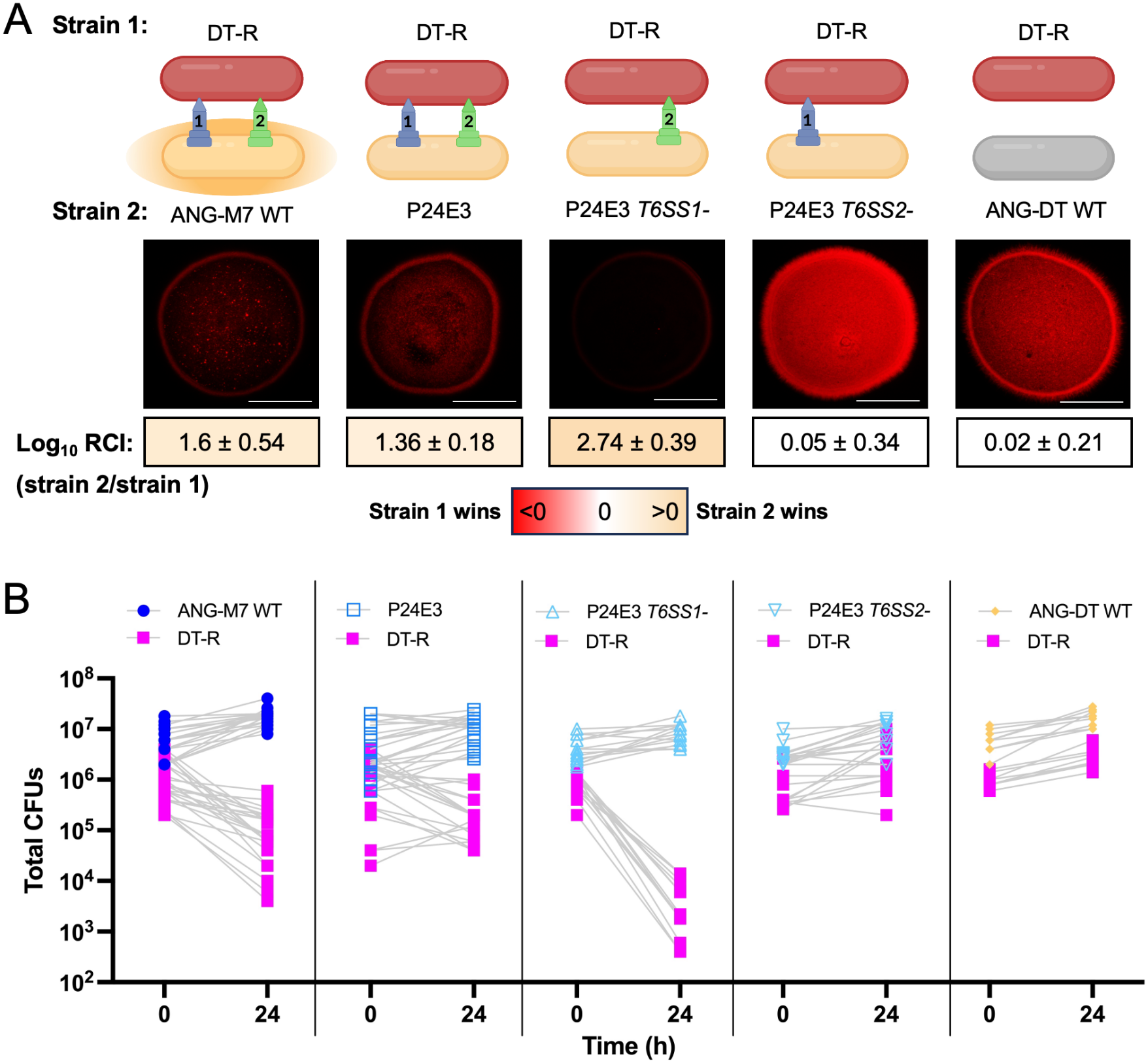
The T6SS2 of ANG-M7 is necessary for contact-dependent killing of ANG-DT. **(A)** Indicated strains of ANG-M7 (strain 2) were cocultured in colonies with the spontaneous resistant strain ANG-DT AMS134, or “DT-R” (strain 1). After 24 h, colonies were imaged for fluorescence of DT-R and total CFUs quantified to calculate the log relative competitive index (RCI). When the log RCI is 0, neither strain outcompetes the other. Scale bars = 3 mm. **(B)** Total CFUs were calculated from the initial coculture mixture and after the coculture colonies were grown for 24 h. Limit of detection is 10^2^ total CFUs.

## Discussion

The expansion of genome sequencing has revealed that some bacteria can possess both short- and long-range weapons that aid in competition (29), but these mechanisms are rarely studied in tandem against the same competitor. Multiple weapons have been studied separately against different competitors, such as the T6SS effectors and secreted small molecules or proteins of *Agrobacterium tumefaciens* (30, 31), *Bacteroides fragilis* (14, 32), *Escherichia coli* (33, 34), *Klebsiella pneumoniae* (35, 36), *Pseudomonas aeruginosa* (37, 38), and *Salmonella enterica* ser. Typhimurium (39, 40). Combinations of these weapons have also been shown to have synergistic antimicrobial effects, as in *Aeromonas dhakensis* (41) and *P. aeruginosa* (8). Here we describe the application of new genetic tools, including transposon and targeted disruptions, to the squid symbiont, *Leisingera* sp. ANG-M7 and demonstrate ANG-M7 uses both a diffusible killing mechanism and a contact-dependent T6SS to eliminate a natural competitor, *Leisingera* sp. ANG-DT.

Although the transposon mutagenesis screen did not implicate a single pathway for the diffusible killing mechanism, it did reveal genes that may be associated with regulation of secondary metabolite gene expression. It is possible that direct disruption of the genetic determinants of the diffusible killing mechanism could be lethal, or greatly reduce growth rates, and therefore would not be recoverable in our screen. Nevertheless, mutants deficient in diffusible killing had disruptions in regulatory and central metabolism genes, including adenosylhomocysteinase (*ahcY*), a (p)ppGpp synthetase, and a sigma 54 regulator. The adenosylhomocysteinase enzyme (EC: 3.13.2.1) catalyzes the reversible hydrolysis of S-adenosyl-L-homocysteine to adenosine and L-homocysteine (42). While this enzyme is not part of any known secondary metabolite biosynthetic operons, it has been shown to regulate production of the antimicrobial, agrocin 84, in *Agrobacterium radiobacter* K84 (43), and can play indirect roles in secondary metabolite synthesis through control of methyltransferase activity (44). The sigma 54 dependent transcriptional regulator disrupted in P34E11 may also be involved in regulating gene expression, as it has been seen to regulate expression of many different natural products in *Myxococcus xanthus* (45). Disruption of (p)ppGpp synthetase, as in the ANG-M7 mutant P40B12, has been linked to inhibition of secondary metabolite expression in *Pseudomonas protegens* (46), *Streptomyces griseus* (47), *Streptomyces coelicolor* (48), *Sorangium cellulosum* (49), and *Pseudomonas* sp. MIS38 (50). Future work applying metabolomics to WT ANG-M7 and the transposon mutants identified in this study would likely inform the mechanism of diffusible killing but are beyond the scope of this study.

Disruption of individual ANG-M7 T6SS clusters showed that contact-dependent killing of ANG-DT requires ANG-M7’s T6SS2. This experiment provides direct functional evidence that a T6SS can mediate interbacterial competition in the genus *Leisingera*. Previous research has identified T6SSs in roseobacter genomes (23), but have not established a killing function. Though one previous study found that deleting the spike protein, VgrG, of *Leisingera aquaemixtae* ECSMC170901 reduced biofilm formation and mussel larval settlement (51). The T6SS1 of ANG-M7 has similarity to T6SS clusters present in other *Leisingera* ANG symbionts (27), but their function has not yet been characterized. The T6SS2 cluster found active here is only present in one other ANG symbiont genome, *Leisingera* sp. JC1. Similar clusters were found in more distantly related marine bacteria, suggesting this cluster is not ancestral to *Leisingera* and was more recently horizontally acquired. Interestingly, disrupting the T6SS1 led to stronger inhibition of ANG-DT than ANG-M7 WT. It is possible that both T6SSs are active and incur a metabolic cost, but only T6SS2 is used for interference competition amongst symbionts. Thus, disrupting T6SS1 may divert more resources to T6SS2, leading to increased killing. Future research is needed to determine the antimicrobial effectors delivered by ANG-M7’s T6SS2 and their inhibitory mechanism in ANG-DT.

Based on these new findings and previous work on ANG development and symbiont biogeography, we propose a model for how competitive mechanisms might impact the diversity and spatial arrangement of symbionts within the host **(Figure 7)**. Complex factors involving both the host (e.g. immunity (52), nutrient provisioning, oxygen levels) and symbiont (e.g. growth requirements, competitive mechanisms) likely shape the ANG microbiome community structure. Environmental bacteria, likely from the sediment (19), initially make contact with the surface of the developing ANG epithelial field and recruitment pores, leading to tubule maturation in the presence of colonizing bacteria (20). Our work provides a new framework to test the role of bacteria-bacteria competition in shaping the developing community. Based on our new findings, we predict that if a tubule is co-colonized by incompatible strains (e.g. ANG-M7 and ANG-DT), initial populations expand through division and the competitor strain (ANG-M7) deploys a diffusible killing mechanism that eliminates all but naturally resistant target cells (ANG-DT). As the resistant ANG-DT population expands, it comes into direct contact with ANG-M7 cells that are also armed with the T6SS2. This complimentary weapon can be used to eliminate the resistant target strain, resulting in a tubule that is dominated by the victor, ANG-M7. It should be noted that our study was conducted *in vitro* under a single set of growth conditions and expression of bacterial weapons can be regulated by specific environmental or competitive cues. Future work will be needed to directly test this prediction in the host, as well as implications of these competitive interactions in the jelly coat of eggs. However, our findings do illustrate how bacteria can accumulate weapons with complementary ranges and utilize them to overcome targets that evolve resistance. A better understanding of how microbes naturally combine weapons with distinct mechanisms of action may inform therapeutic strategies to treat infections or manipulate microbial communities.

**Figure 7.**
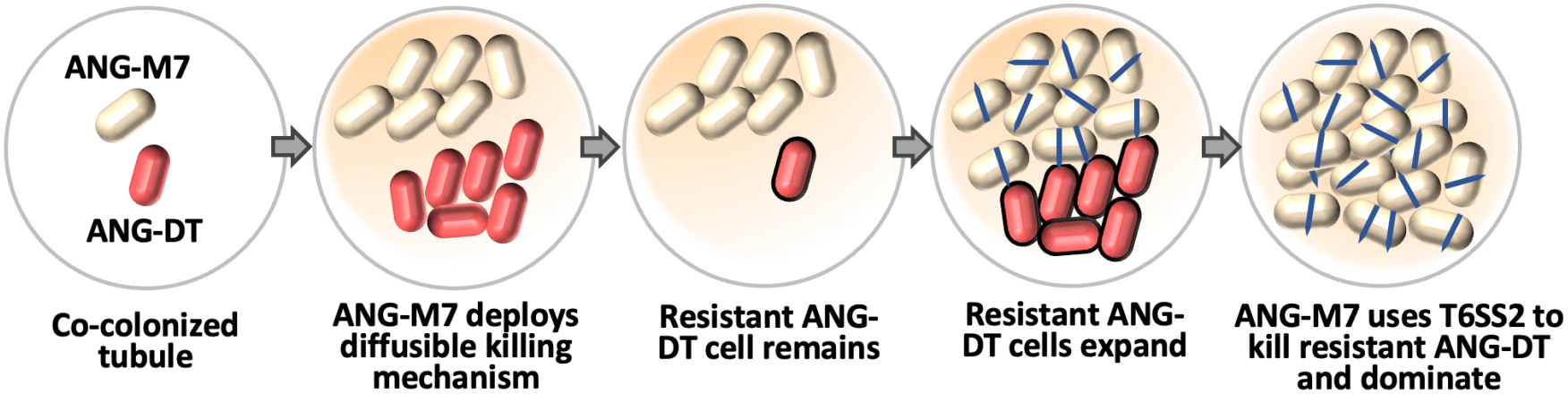
Model of combined arms competition in ANG tubules. Initial tubule space is co-colonized by ANG-M7 and ANG-DT. Both populations expand in size and ANG-M7 deploys a diffusible mechanism that kills the majority of ANG-DT cells. A spontaneous resistant ANG-DT cell remains and expands its population. ANG-M7 uses its T6SS2 to eliminate resistant ANG-DT cells and dominate the niche.

## Materials and Methods

See SI Appendix for a detailed description of all materials and methods used in this study, including construction of plasmids and bacterial strains, growth conditions, coincubation assays, transposon screen and insertion site sequencing, transcriptome sequencing, and genome sequencing and analysis. Bacterial strains and plasmids used are listed in **SI Appendix**, **Table S3**.

## Data Availability

Transcriptome reads are available at NCBI GEO accession number GSE316061. Genome assemblies and raw reads are available under BioProject accession PRJNA1533954.

## Acknowledgments

We would like to thank Wayne Lee for helpful discussions. Research was funded by NIGMS grant R35 GM137886 to ANS and Ohio Wesleyan University startup funds to AMS. AMS was supported by a NIGMS IRACDA postdoctoral fellowship at UNC-CH. SVN was supported by NIH NIGMS 1R35GM163901-01, NSF IOS-2247195, and Gordon and Betty Moore Foundation 9349 and 12342.

