## Supplemental Material for "Hawaiian bobtail squid symbiont, *Leisingera* sp. ANG-M7, uses a “combined arms” strategy to overcome competitor resistance"

**Email:** amsuria@owu.edu

*Alecia N. Septer

**Email:** asepter@email.unc.edu

### Supporting Materials and Methods

#### Bacterial strains, plasmids, and culture conditions

All strains and plasmids used in this study are listed in **Table S3**. All *Leisingera* strains were grown aerobically at 28°C in seawater tryptone (SWT) medium (5 g/L tryptone, 3 g/L yeast extract, 700 ml/L artificial seawater [Instant Ocean sea salts, Blacksburg, VA, USA], 300 ml/L deionized water). *E. coli* strains were grown aerobically at 37°C in lysogeny broth (LB) or brain heart infusion (BHI) media when erythromycin was added. Overnight liquid cultures were prepared in 3.0 mL broth and shaking at 200 rpm, unless otherwise stated. Antibiotic concentrations for selection of *Leisingera* strains were 50 µg/ml erythromycin, 70 µg/ml gentamicin, and 150 µg/ml kanamycin. Antibiotic concentrations for selection of *E. coli* strains were 150 µg/ml erythromycin and 30 µg/ml gentamicin. Growth curves of strains were performed over 24 h in a Tecan infinite 200 pro plate reader at 600 nm with readings taken every hour, shaking before each reading. In all coincubation assays described below, the “target strain” is the one that will potentially be inhibited and the “test strain” is the potential inhibitor.

#### Differential tagging of strains

In order to visualize and quantify mixed strains in coculture, plasmids with different fluorescent proteins and antibiotic resistance genes were utilized. These plasmids **(Table S3)** were introduced into all *Leisingera* strains via conjugation with *E. coli* RHO3 as previously described (1). The plasmid pAMS006 was constructed from the chloramphenicol-resistant ($Cm^R$) pGS001 backbone (1) by replacing the mCherry gene with the GFP gene from pVSV102 (2) using SLIC cloning (3). For the liquid coculture time-series, the natural kanamycin resistance ($Kan^R$) of the *Leisingera* test strains was used to select against the pGS002 tagged target strain.

#### Zone of inhibition (ZOI) assay

All strains were grown on selective SWT agar for two days prior to the start of the assay. Inocula were prepared by resuspending colonies in 1.0 mL SWT broth and normalizing to an $OD_{600} = 1.0$. A lawn of the target strain was prepared by spreading 100 µL of the normalized inoculum on SWT agar and allowing to dry. Test strain inocula were spotted (10 µL) on the surface of the target lawn. Cell-free spent media of the test strains were prepared from overnight cultures by centrifuging at 10,000 x g for 8 min to pellet cells and then filtering the supernatant through a 0.22 µm filter. Spent media or controls (10 mg/ml kanamycin or sterile SWT broth) were spotted (10 µL) on a sterile filter disc on the target lawn. All plates were incubated for 48 h at room temperature prior to imaging. FIJI (4) was used to measure the zone of inhibition by subtracting the diameter of the test colony or filter disc from the diameter of the zone of inhibition to account for any differences in colony size. ZOI diameters were compared using unpaired t-tests with data from at least four biological replicates.

#### Solid-surface diffusible killing assay

Strains were grown as described for the ZOI assay above. To determine if a strain can inhibit another on an agar surface without the two strains touching, inocula (10 µL) were spotted in close proximity (approximately <2-3 mm). The test strain was either plated at the same time as the target strain, or the test strain was plated and incubated for 24 h at room temperature before the target strain was plated. Once the target strain was spotted, plates were incubated for 72 h prior to imaging. Kanamycin (50 mg/ml) spotted on a sterile filter disc was used as a positive inhibition control.

#### Liquid coincubation assay

The target and test strains were grown overnight as described above. Cultures were pelleted by centrifugation and washed with fresh SWT broth to remove selective antibiotics prior to coculture. Target and test strains were mixed in a 1:10 ratio in 6.0 mL SWT broth by normalizing the test strain to an $OD_{600} = 0.5$ and the target strain to an $OD_{600} = 0.05$. Aliquots were plated for CFU/ml quantification at 0 h, 2 h, 4 h, 6 h, 8 h, and 24 h, as previously described (5).

#### Contact-dependent coincubation assay

Overnight cultures of differentially tagged strains were normalized to an $OD_{600} = 1.0$, washed, and resuspended in fresh SWT broth. Strains were combined in a 1:1 ratio and 10 µL spotted on an SWT agar plate. Spots were allowed to dry fully before incubating at 29°C for 24 h. Coincubation colonies were imaged with white light and fluorescent light to visualize where each strain grew in the colony. After imaging, coincubation colonies were resuspended in 1.0 ml SWT, diluted, and plated to calculate total CFUs and the relative competitive index (RCI) as previously described (5). Paired t-tests of ANG-DT total CFUs from 0 to 24 h were calculated to determine significant changes ($p<0.005$). To combine the ZOI and contact-dependent coincubation assays, coincubation mixes were plated on a lawn of the target strain, similar to if a single test strain was spotted as described above.

#### Predicting and comparing secondary metabolite biosynthetic gene clusters

The following genome assemblies were downloaded from NCBI GenBank: *Leisingera* sp. ANG1 (GCF_000203975.2), *Leisingera* sp. ANG-M7 (GCF_000813965.1), and *Leisingera* sp. ANG-DT (GCF_000813785.1). The antibiotics and secondary metabolite analysis shell, antiSMASH v.6.1.1 (6) was used to predict secondary metabolite gene clusters in these genomes. The homogeneity of the predicted gene clusters was compared using the pangenomic workflow of Anvi’o v.7.0 (7, 8). Anvi’o defines geometric homogeneity as the degree of geometric configuration between the genes in a cluster based on the gap/residue patterns from the alignment. Functional homogeneity compares the biochemical properties of the aligned residues based on amino acid characteristics (nonpolar, polar charged, aromatic, acidic, basic, etc.). Both geometric and functional homogeneity are scored from 1 (completely homogenous) to 0 (completely heterogenous).

#### Mutant strain construction

*(1) Transposon Mutagenesis.* Random transposon mutants of *Leisingera* sp. ANG-M7 were created by conjugation with *E. coli* RHO3 pEVS170, a mini-Tn5-$erm^R$ delivery vector (9). The *E. coli* RHO3 strain is a diaminopimelic acid (DAP) auxotroph that requires the addition of 100 µM DAP to the growth media. Conjugation was performed by spotting a concentrated mix ($OD_{600} = 1.0$) of ANG-M7 and *E. coli* RHO3 pEVS170 in a 1:1 ratio on SWT + 100 µM DAP agar. The conjugation colony was incubated at 29°C for 18 h, then resuspended and plated on SWT + 50 µg/ml erythromycin to select for ANG-M7 transposon mutants.

(2) *Targeted gene disruption.* To create separate targeted disruptions of the two Type VI Secretion System (T6SS) clusters in the *Leisingera* sp. ANG-M7 transposon mutant, P24E03, two

plasmids were created: pAMS007 to disrupt T6SS1 and pAMS008 to disrupt T6SS2 **(Table S3)**. Both of these plasmids use the pEVS118 backbone (10). To create these plasmids, either 922 bp of the T6SS1 *tssM* gene (pAMS007) or 973 bp of the T6SS2 *tssF* gene (pAMS008) were amplified and inserted at the KpnI restriction enzyme recognition site of pEVS118 by addition of 20 bp overhangs and using NEBuilder HiFi DNA Assembly Master Mix (New England Biolabs, Ipswich, MA, USA). Plasmids were transformed into OneShot Pir+ cells and selected using chloramphenicol. A plasmid miniprep of successful transformants was performed using the ZR plasmid miniprep kit (Zymo Research, Irvine, CA, USA). Plasmid DNA was sent to Plasmidsaurus (San Francisco, CA, USA) for sequencing to confirm accurate construction. *E. coli* RHO3 cells were transformed with the plasmid DNA and then conjugated with P24E03 as previously described (1). Whole genome Nanopore sequencing of P24E03 *T6SS1-* and P24E03 *T6SS2-* mutants was completed by Plasmidsaurus to confirm the plasmid disrupted the *tssM* or *tssF* gene via homologous recombination as expected.

#### Transposon mutant screen

ANG-M7 transposon mutants were screened for loss of the ability to inhibit *Leisingera* sp. ANG-DT in an initial 96-well liquid coculture assay (see diagram in **Figure 3a**). An inoculum plate was prepared by using a toothpick to transfer cells from a mutant colony into a well of the 96-well plate, containing 180 µl of SWT broth. Each plate had mutants originating from at least three different conjugation spots to reduce the chance of screening sister mutants carrying the same transposon insertion. This plate was incubated overnight at 29°C and the $OD_{600}$ was measured using a Tecan infinite 200 pro plate reader to determine if a mutant had a severe growth defect compared to ANG-M7 WT ($OD_{600} = <1.0$). To prepare the coculture plate, ANG-DT pGS002 was normalized to an $OD_{600} = 0.02$ in SWT broth and used to fill a new 96-well plate (180 µl per well). Each well of the coculture plate was inoculated with 1 µl of ANG-M7 transposon mutant inoculum and incubated at 29°C for 24 h. Each coculture plate contained the following controls in triplicate: SWT broth alone (blank), ANG-M7 WT + ANG-DT pGS002 (target inhibition), and ANG-DT WT + ANG-DT pGS002 (no target inhibition).

The mCherry fluorescence of the coculture plate was measured as a proxy for ANG-DT growth in a Tecan plate reader at excitation wavelength 535 nm and emission wavelength 595 nm. To compare fluorescent readings across coculture plates, the percent of “no target inhibition” well fluorescence was calculated for each experimental well by dividing the fluorescence of ANG-DT pGS002 grown with a mutant over the fluorescence of ANG-DT pGS002 grown with ANG-DT WT and multiplying by 100. Any mutant that had ≥70% of ANG-DT WT fluorescence, indicating a loss of inhibitory activity, was selected for a follow up zone of inhibition assay as described above. Mutants that had ≥70% of ANG-DT WT fluorescence, but also had a severe growth defect were not included in the ZOI screen step. Any mutants with a ZOI significantly smaller than ANG-M7 WT, as determined by unpaired t-tests ($p<0.005$), were selected for transposon insertion site sequencing.

#### Transposon insertion site sequencing

One of three methods was used to identify the random transposon insertion site in the ANG-M7 mutant genomes:

(1) *Inverse PCR (iPCR).* Mutants of interest were grown in SWT broth for 16 h and DNA extracted using the Zymo *Quick*-DNA Fungal/Bacterial Miniprep kit following the manufacturer’s protocol. The mutant DNA (2 µg) was digested with the HhaI restriction enzyme (New England Biolabs, Ipswitch, MA) for 20 min at 37°C. Fragmented DNA was concentrated to 17 µL using the

Zymo DNA Clean & Concentrator-5 kit. Concentrated DNA fragments were self-ligated in a 20 µL T4 DNA ligase (New England Biolabs, Ipswitch, MA) reaction at room temperature for 10 min. These circularized DNA fragments were used as a template for iPCR with primers that anneal to the transposon and extend into neighboring genomic DNA. To perform iPCR the Phusion polymerase (New England Biolabs, Ipswitch, MA) with high GC buffer and primers AS1100 and 170EXT **(Table S3)** were used in the following cycling conditions: 1 cycle of 95°C for 3 min; 5 cycles of 95°C for 30 sec, 60°C for 1 min, and 72°C for 4 min; 30 cycles of 95°C for 30 sec, 68°C for 30 sec, and 72°C for 2 min; and 1 cycle of 72°C for 1 min. PCR products were sent to Eton Bioscience (San Diego, CA) for Sanger sequencing.

(2) *Pooled mutant genome sequencing.* Each mutant of interest was grown for 16 h in SWT broth. The cultures were normalized to an $OD_{600}$ = 3.0, washed with fresh SWT broth, and then pelleted by centrifugation. Cell pellets were resuspended in 50 µL SWT, pooled, and shipped on dry ice to SeqCenter (Pittsburgh, PA) for DNA extraction and Oxford Nanopore MinION sequencing. A total of 68,968 reads were sequenced, yielding $3.75 \text{ x } 10^8$ bp and a mean read length of 5,438 bp. This read pool was used as the query of a BLASTn search against the ANG-M7 WT genome (GCF_000813965.1) and the pEVS170 plasmid (Genbank accession MH370733). This search yielded 105 reads that aligned to both references, which were manually inspected to determine the insertion sites. To match the insertion site to an individual mutant strain from the pool, primers **(Table S3)** were designed that would anneal to a region beginning in the transposon and extending into the genome for each of the six unique insertion sites identified.

(3) *Individual mutant genome sequencing.* For mutants whose insertion sites could not be identified by either of the above two methods, genomic DNA was extracted as above for iPCR. Bacterial genome sequencing was performed by Plasmidsaurus (Eugene, OR) using Oxford Nanopore Technology with custom analysis and annotation. The insertion site was found through a BLASTn search using the transposon sequence as the query.

#### Homoserine lactone detection

Homoserine lactone (HSL) production was detected using a well-diffusion assay as previously described (11). Briefly, AB minimal agar containing 0.5% glucose, 0.5% casamino acids, 5-bromo-4-chloro-3-indolyl-β-D-galactopyranosdie (X-gal), and the HSL-sensing strain, *Agrobacterium tumefaciens* NTL4 pZLR4 was prepared. Test strains were grown overnight in SWT broth containing 30 µM $FeCl_3$, 0.5% glucose, and 0.5% casamino acids to induce HSL production. Supernatant from test strains was filtered through a 0.22 µm and added to wells cored into the reporter plates. Plates were incubated at 29°C for 24 h, after which time cleavage of X-gal in the media by the reporter strain produces a halo of blue color around the well, indicating HSLs were produced. Fiji was used to measure the diameter of HSL diffusion from the well.

#### Transcriptome sequencing and differential expression analysis

Individual liquid cultures of *Leisingera* sp. ANG-M7 WT and the mutant strains P24E03, P08F01, and P40B12 were prepared in triplicate by normalizing the inoculum to an $OD_{600}$ = 0.5 in 5.0 mL SWT and incubating at 29°C, 200 rpm, for 8 h. After incubation, cells were harvested for immediate RNA extraction using the *mir*Vana miRNA isolation kit (Invitrogen, Waltham, MA) following the manufacturer protocol. Total RNA was treated with TURBO DNase (Invitrogen, Waltham, MA) for 1 h and quantified using the Quant-iT RiboGreen RNA Reagent (Invitrogen, Waltham, MA). Library preparation and Illumina sequencing were performed by SeqCenter

(Pittsburgh, PA), resulting in an average of $4.34 \times 10^7 \pm 2.9 \times 10^6$ single-end, 175 bp raw reads **(Table S4)**.

Raw transcriptome reads were checked for quality using FastQC v.0.11.8 (12). Trimmomatic v.0.36 (13) was used to remove adapters and quality trim with the following settings: sliding window size = 4, sliding window minimum quality = 20, head crop length = 0, leading minimum quality = 3, trailing minimum quality = 3, minimum read length = 45. Trimmed reads were mapped to the *Leisingera* sp. ANG-M7 WT genome (GCF_000813965.1) using Bowtie2 v. 2.3.4 (14) with default settings and Samtools v.1.10 (15) to convert SAM to BAM files sorted by coordinate order. Read counts were calculated using the featureCounts tool in the Subread v.2.0.1 package (16). Genes with raw counts less than 5 were removed from the analysis. Read counts were TMM normalized and differential expression analysis was performed using EdgeR (17) and DESeq2 (18). Enriched GO terms and pathways from differentially expressed genes were reported using ShinyGO v.0.82 (19) with an FDR cutoff 0.05 and pathway size minimum 2 and maximum 5,000. KEGG pathway reconstruction was performed using GhostKOALA (20).

#### Genome sequencing and type VI secretion system (T6SS) detection

The genomes of *Leisingera* sp. ANG-M7 and *Leisingera* sp. JC1 were sequenced. Genomic DNA was extracted from overnight liquid cultures using the Zymo Quick-DNA Fungal/Bacterial kit (Irvine, CA, USA) following manufacturer protocols. Samples were lysed in the “ZR BashingBead Lysis Tubes” for 10 min using a Vortex-Genie 2. Concentration and purity of DNA were measured on a spectrophotometer (Eppendorf BioSpectrophotometer basic). DNA was sent for standard Oxford Nanopore long-read sequencing at Plasmidsaurus (San Franciso, CA, USA). Reads were trimmed using Filtlong v.0.2.1 (https://github.com/rrwick/filtlong) with default parameters, assembled with Flye v.2.9.1 (21), polished with Medaka v.1.7.2 (https://github.com/nanoporetech/medaka), and annotated with Prokka v1.14.6 (22). The T6SS gene clusters were predicted using the python and R script HAMBURGER (HMmer Based UndeRstandinG of gene clustERs; https://github.com/djw533/hamburger) (23) as previously described (24).

### Figures

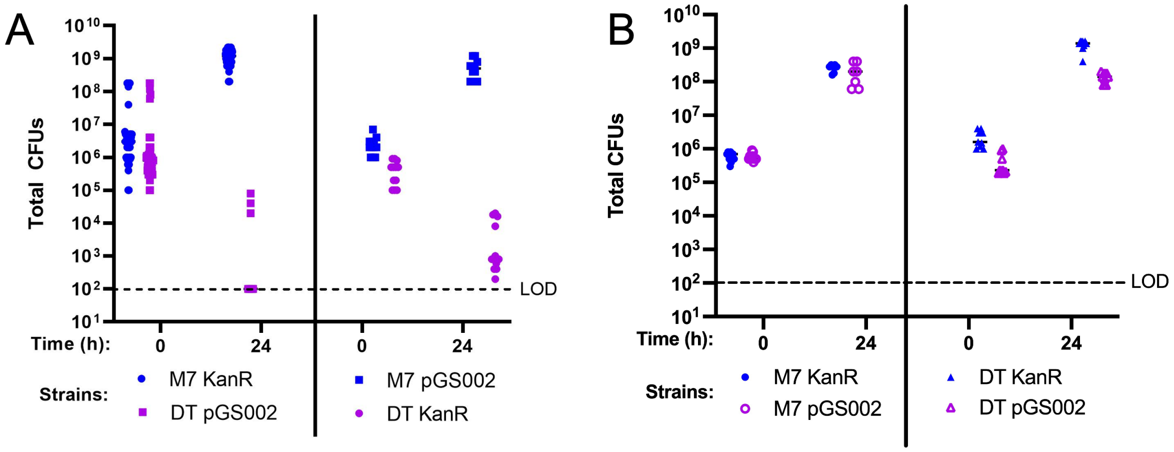



**Figure S1. Total CFUs of strains grown with different antibiotic selection or self. (A)** In contact-dependent coincubation colonies, swapping the type of antibiotic resistance does not alter ANG-M7’s ability to inhibit ANG-DT over 24 h. $Kan^R$ denotes spontaneously-acquired resistance to kanamycin at 50 µg/ml. The pGS002 plasmid provides gentamycin resistance at 70 µg/ml. **(B)** Differentially tagged pairs of ANG-M7 or ANG-DT do not inhibit self in contact-dependent colonies after 24 h. LOD = limit of detection.

A B

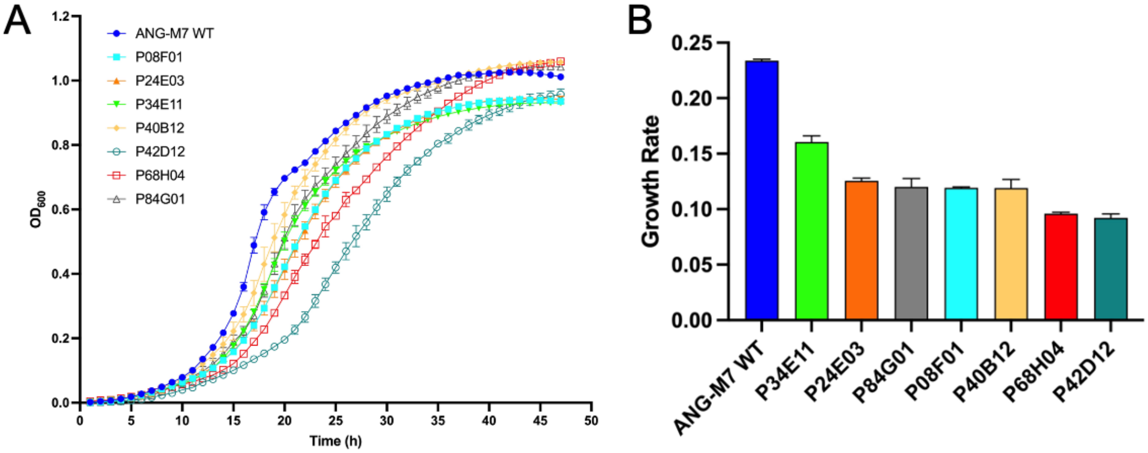


C

| **Strain** | **Average $OD_{600}$ at 48 h** |
| --- | --- |
| ANG-M7 WT | 1.01 ± 0.01 |
| P08F01 | 0.935 ± 0.004 |
| P24E03 | 0.941 ± 0.011 |
| P34E11 | 0.930 ± 0.004 |
| P40B12 | 1.06 ± 0.008 |
| P42D12 | 0.957 ± 0.017 |
| P68H04 | 1.06 ± 0.006 |
| P84G01 | 1.04 ± 0.005 |

**Figure S2. Growth of ANG-M7 WT and ANG-M7 transposon mutants in SWT liquid culture.** **(A)** Growth curves of significant transposon mutants and ANG-M7 WT grown in SWT broth for 48 hours. **(B)** Growth rates of all strains calculated from the growth curves. **(C)** Final $OD_{600}$ measurements at 48 h. Results from three biological replicates.

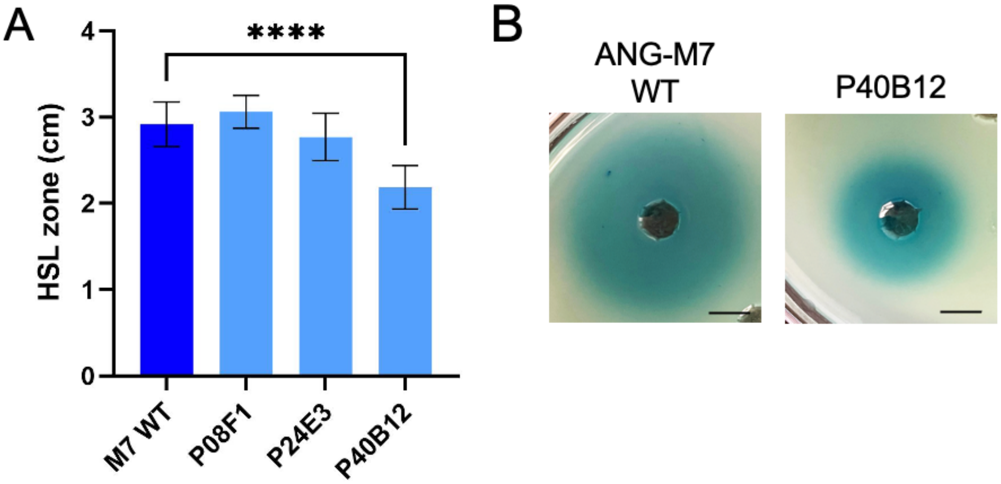


**Figure S3. Transposon mutant P40B12 produces significantly less homoserine lactone than ANG-M7 WT. (A)** Diameter of the x-gal zone produced when homoserine lactones (HSLs) are present in the supernatant of ANG-M7 WT and transposon mutants. The HSL zone produced by P40B12 is significantly smaller ($p < 0.0001$) than the zone of M7 WT, as seen in representative images **(B)**. Data are an average of three experimental replicates. Scale bars, 5 mm.

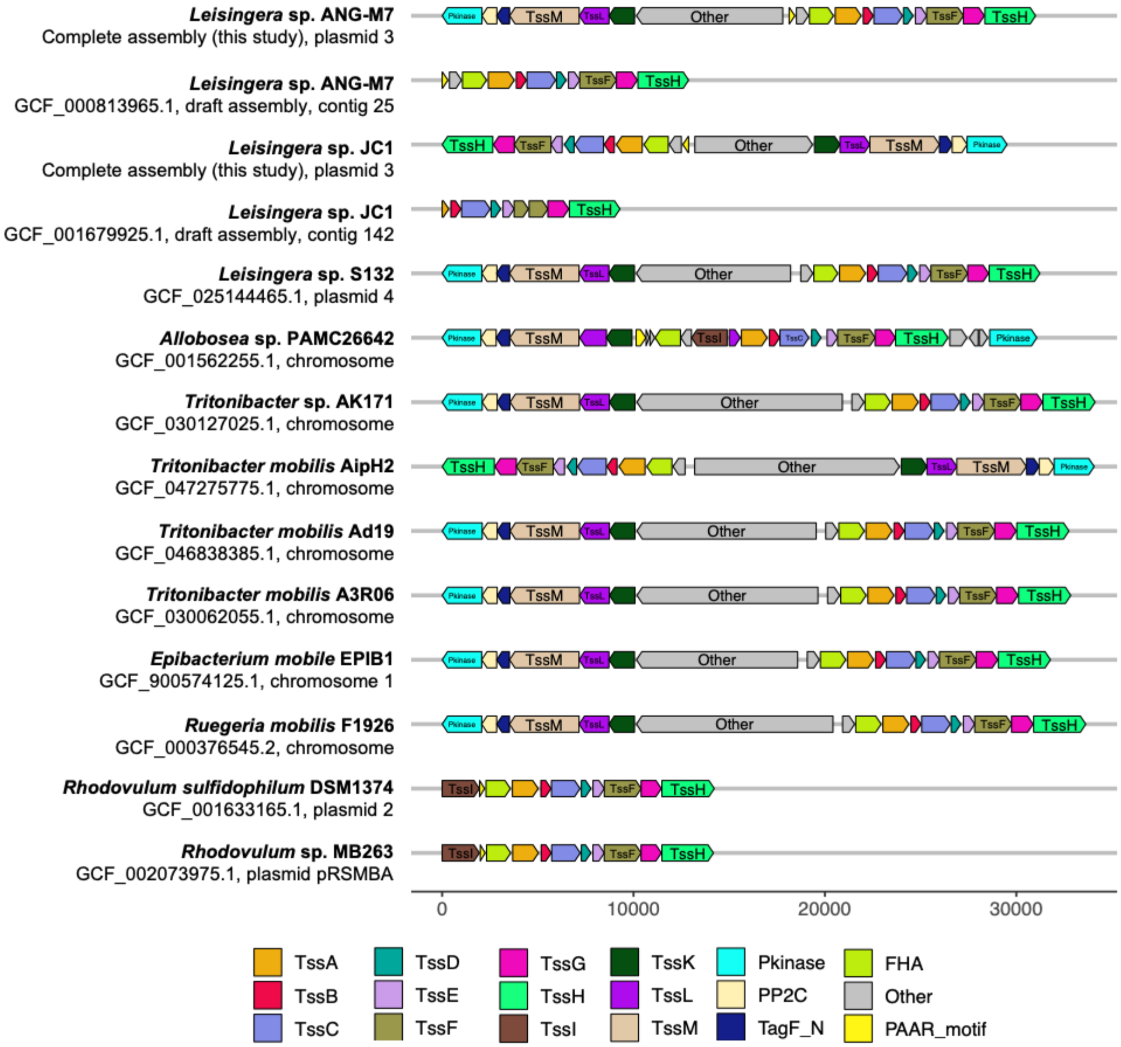


**Figure S4. Comparison of T6SS2 gene cluster present in *Leisingera* sp. ANG-M7 and other bacteria.** Genes are drawn to scale at bottom of figure (bp). Genes labeled as “other” do not have a currently described function associated with the T6SS. Complete assemblies of ANG-M7 and JC1 are from this study in comparison to previously published draft assemblies. Contig, plasmid, or chromosome label under strain name notes the location of the T6SS cluster in that assembly.

### Tables

**Table S1**. **Average Zones of inhibition of ANG symbionts competed against each other.** NA, not tested.

| | Target strain (lawn) - Diameter of zone of inhibition (cm) | | | | | | | | | | | | |
|---|---|---|---|---|---|---|---|---|---|---|---|---|---|
| **Test strain (spot)** | **ANG1** | **ANG-DT** | **ANG-M1** | **ANG-M6** | **ANG-M7** | **ANG-S** | **ANG-S3** | **ANG-S5** | **ANG-VP** | **ANG21** | **ANG-R** | **ANG-S4** | **ANG-S1** |
| ***Leisingera* sp. ANG1** | 0 | 0 | 0 | 0 | 0 | 0 | 0 | 0 | 0 | 0.43 ± 0.17 | 0 | 0.57 ± 0.01 | 0 |
| ***Leisingera* sp. ANG-DT** | 0 | 0 | 0 | 0 | 0 | 0 | 0 | 0 | 0 | 0.33 ± 0.06 | 0 | 0.28 ± 0.01 | 0 |
| ***Leisingera* sp. ANG-M1** | 0 | 0 | 0 | 0 | 0 | 0 | 0 | 0 | 0 | 0 | 0 | 0.47 ± 0.04 | 0 |
| ***Leisingera* sp. ANG-M6** | 0 | 0 | 0 | 0 | 0 | 0 | 0 | 0 | 0 | 0.53 ± 0.04 | 0 | 0.41 ± 0.03 | 0 |
| ***Leisingera* sp. ANG-M7** | 0 | 1.03 ± 0.15 | 0 | 0 | 0 | 0 | 0 | 0 | 0 | 0.4 ± 0.09 | 0 | 0.67 ± 0.06 | 0 |
| ***Leisingera* sp. ANG-S** | 0 | 0 | 0 | 0 | 0 | 0 | 0 | 0 | 0 | 0.34 ± 0.08 | 0 | 0.59 ± 0.01 | 0 |
| ***Leisingera* sp. ANG-S3** | 0 | 0 | 0 | 0 | 0 | 0 | 0 | 0 | 0 | 0.35 ± 0.04 | 0 | 0.66 ± 0.07 | 0 |
| ***Leisingera* sp. ANG-S5** | 0 | 0 | 0 | 0 | 0 | 0 | 0 | 0 | 0 | 0.31 ± 0.09 | 0 | 0.59 ± 0.04 | 0 |
| ***Leisingera* sp. ANG-VP** | 0 | 0 | 0 | 0 | 0 | 0 | 0 | 0 | 0 | 0.22 ± 0.04 | 0 | 0.23 ± 0.05 | 0 |
| ***Muricauda* sp. ANG21** | 0 | 0 | 0 | 0 | 0 | 0 | 0 | 0 | 0 | 0 | 0 | 0 | 0 |
| ***Ruegeria* sp. ANG-R** | 0 | 0 | 0 | 0 | 0 | 0 | 0 | 0 | 0 | 0.28 ± 0.12 | 0 | 0 | 0 |
| ***Ruegeria* sp. ANG-S4** | 0 | 0 | 0 | 0 | 0 | 0 | 0 | 0 | 0 | 0 | 0 | 0 | NA |
| ***Tateyamaria* sp. ANG-S1** | 0 | 0 | 0 | 0 | 0 | 0 | 0 | 0 | 0 | 0 | 0.23 ± 0.11 | 0 | 0 |

**Table S2. Similarity of predicted antiSMASH gene clusters between *Leisingera* sp. ANG-M7, *Leisingera* sp. ANG1, and *Leisingera* sp. ANG-DT genomes.** Both geometric and functional homogeneity are scored from 1 (completely homogenous) to 0 (completely heterogenous). Abbreviations: BGC, biosynthetic gene cluster; NAPPA, non-alpha poly-amino acids; RiPP, ribosomally synthesized and post-translationally modified peptides; RRE, RiPP recognition element; T1PKS, Type I polyketide synthase.

| Genome | BGC Cluster Number | Contig | Position (bp) | antiSMASH BGC prediction | Similar BGC clusters | Anvi'o Functional Homogeneity Average | Anvi'o Functional Homogeneity Standard Deviation | Anvi'o Geometric Homogeneity Average | Anvi'o Geometric Homogeneity Standard Deviation |
|---|---|---|---|---|---|---|---|---|---|
| ANG-M7 | 1 | 1 | 466,075 - 467,601 | Betalactone | ANG1 cluster 7, ANG-DT cluster 1 | 0.981 | 0.016 | 0.984 | 0.068 |
| ANG-M7 | 2 | 13 | 19,710 - 20,378 | Homoserine lactone | None | - | - | - | - |
| ANG-M7 | 3 | 13 | 51,548 - 52,213 | Homoserine lactone | None | - | - | - | - |
| ANG-M7 | 4 | 17 | 120,158 - 121,012 | RiPP-like | ANG1 cluster 2, ANG-DT cluster 3 | 0.977 | 0.017 | 0.999 | 0.001 |
| ANG-M7 | 5 | 25 | 57,712 - 59,424 | Siderophore | ANG1 cluster 5, ANG-DT cluster 9 | 0.960 | 0.023 | 0.965 | 0.080 |
| ANG-M7 | 6 | 4 | 183,322 - 184,686 | Thioamitides | ANG1 cluster 4, ANG-DT cluster 8 | 0.965 | 0.041 | 0.997 | 0.010 |
| ANG-M7 | 7 | 5 | 342,637 - 343,278 | Homoserine lactone | ANG1 cluster 6, ANG-DT cluster 4 | 0.969 | 0.032 | 0.980 | 0.050 |
| ANG-M7 | 8 | 7 | 56,216 - 62,668 | T1PKS | ANG1 cluster 9, ANG-DT cluster 7 | 0.948 | 0.036 | 0.991 | 0.027 |
| ANG-M7 | 9 | 8 | 65,837 - 66,424 | Homoserine lactone | None | - | - | - | - |
| ANG-M7 | 10 | 9 | 17,045 - 18,469 | RRE-containing | ANG1 cluster 3, ANG-DT cluster 6 | 0.940 | 0.034 | 0.970 | 0.091 |
| ANG-DT | 1 | 1 | 24,836 - 26,362 | Betalactone | ANG1 cluster 7, ANG-M7 cluster 1 | 0.981 | 0.016 | 0.984 | 0.068 |
| ANG-DT | 2 | 1 | 232,093 - 232,833 | Homoserine lactone | ANG1 cluster 1 | 0.989 | 0.013 | 1.000 | 0.000 |

| | | | | | | | | | |
|---|---|---|---|---|---|---|---|---|---|
| ANG-DT | 3 | 10 | 61,210 - 62,064 | RiPP-like | ANG1 cluster 2, ANG-M7 cluster 4 | 0.977 | 0.017 | 0.999 | 0.001 |
| ANG-DT | 4 | 11 | 60,049 - 60,690 | Homoserine lactone | ANG1 cluster 6, ANG-M7 cluster 7 | 0.969 | 0.032 | 0.980 | 0.050 |
| ANG-DT | 5 | 13 | 6,529 - 10,614 | NAPAA | ANG1 cluster 8 | 0.993 | 0.007 | 0.974 | 0.061 |
| ANG-DT | 6 | 20 | 118,887 - 120,311 | RRE-containing | ANG1 cluster 3, ANG-M7 cluster 10 | 0.940 | 0.034 | 0.970 | 0.091 |
| ANG-DT | 7 | 21 | 54,730 - 61,179 | T1PKS | ANG1 cluster 9, ANG-M7 cluster 8 | 0.948 | 0.036 | 0.991 | 0.027 |
| ANG-DT | 8 | 31 | 38,071 - 39,276 | Thioamitides | ANG1 cluster 4, ANG-M7 cluster 6 | 0.965 | 0.041 | 0.997 | 0.010 |
| ANG-DT | 9 | 66 | 11,078 - 12,844 | Siderophore | ANG1 cluster 5, ANG-M7 cluster 5 | 0.960 | 0.023 | 0.965 | 0.080 |
| ANG1 | 1 | 1 | 100,714 - 101,454 | Homoserine lactone | ANG-DT cluster 2 | 0.989 | 0.013 | 1.000 | 0.000 |
| ANG1 | 2 | 1 | 912,441 - 913,295 | RiPP-like | ANG-DT cluster 3, ANG-M7 cluster 4 | 0.977 | 0.017 | 0.999 | 0.001 |
| ANG1 | 3 | 12 | 49,566 - 50,990 | RRE-containing | ANG-DT cluster 6, ANG-M7 cluster 10 | 0.940 | 0.034 | 0.970 | 0.091 |
| ANG1 | 4 | 3 | 352,173 - 353,537 | Thioamitides | ANG-DT cluster 8, ANG-M7 cluster 6 | 0.965 | 0.041 | 0.997 | 0.010 |
| ANG1 | 5 | 3 | 446,720 - 448,486 | Siderophore | ANG-DT cluster 9, ANG-M7 cluster 5 | 0.960 | 0.023 | 0.965 | 0.080 |
| ANG1 | 6 | 6 | 458,689 - 459,330 | Homoserine lactone | ANG-DT cluster 4, ANG-M7 cluster 7 | 0.969 | 0.032 | 0.980 | 0.050 |
| ANG1 | 7 | 8 | 87,372 - 88,898 | Betalactone | ANG-DT cluster 1, ANG-M7 cluster 1 | 0.981 | 0.016 | 0.984 | 0.068 |
| ANG1 | 8 | 8 | 233,986 - 238,071 | NAPAA | ANG-DT cluster 5 | 0.993 | 0.007 | 0.974 | 0.061 |
| ANG1 | 9 | 8 | 574,002 - 580,451 | T1PKS | ANG-DT cluster 7, ANG-M7 cluster 8 | 0.948 | 0.036 | 0.991 | 0.027 |

**Table S3. Strains, plasmids, and primers used.**

| **Strain** | **Relevant Characteristics** | **Reference** |
| --- | --- | --- |
| *Agrobacterium tumefaciens* NTL4 pZLR4 | *traG::lacZ*\|*traR* reporter responsive to homoserine lactones | (25) |
| *E. coli* DH5α | F’/endA1 hsdR17 glnV44 thi-1 recA1 gyrA relA1 Δ(lacIZYA-argF)U169deoR(f80dlacIΔ(lacZ)M15) | (26) |
| *E. coli* DH5αλ pir | λ*pir* derivative of DH5α | (10) |
| *E. coli* RHO3 | SM10 (λpir)1 Δasd::FRT ΔaphA::FRT | (27) |
| *Leisingera* sp. ANG1 | WT isolated from *E. scolopes* accessory nidamental gland | (28) |
| *Leisingera* sp. ANG-DT | WT isolated from *E. scolopes* accessory nidamental gland | (29) |
| *Leisingera* sp. ANG-DT AMS134 | *Leisingera* sp. ANG-DT pGS002 spontaneous resistant mutant to ANG-M7 diffusible killing | This study |
| *Leisingera* sp. ANG-M7 | WT isolated from *E. scolopes* accessory nidamental gland | (29) |
| *Leisingera* sp. ANG-M7 P24E3 *T6SS1-* | Transposon mutant of *Leisingera* ANG-M7 P24E3 with pAMS007 disruption of T6SS1 | This study |
| *Leisingera* sp. ANG-M7 P24E3 *T6SS2-* | Transposon mutant of *Leisingera* ANG-M7 P24E3 with pAMS008 disruption of T6SS2 | This study |
| **Plasmid** | **Relevant Characteristics** | **Reference** |
| pAMS006 | pGS001 backbone (pBBR1MCS-5, chloramphenicol resistance) with GFP replaced for mCherry | This study |
| pAMS007 | pEVS118 backbone + *Leisingera* sp. ANG-M7 T6SS1 *tssM*/*icmF* gene (to disrupt T6SS1) | This study |
| pAMS008 | pEVS118 backbone + *Leisingera* sp. ANG-M7 T6SS2 *tssF* (*vasA*) gene (to disrupt T6SS2) | This study |
| pEVS118 | R6K gamma, *oriV, oriT,* CmR suicide vector | (10) |
| pEVS170 | mini-Tn5, oriT, ErmR, KanR | (9) |
| pGS001 | *mCherry+*, LacZ, mob, CmR | (1) |
| pGS002 | *mCherry+*, LacZ, mob, GmR | (1) |
| pVSV102 | *GFP*, KanR | (2) |
| **Primer** | **Sequence (5' - 3')** | **Amplification Target** |
| AS1100 | GGCATTTCAGTCAGTTGCTCAATGTA | Tn5 transposon of pEVS170 |

| | | |
|---|---|---|
| 170EXT | GCACTGAGAAGCCCTTAGAGCC | Tn5 transposon of pEVS170 |
| AMS21_F | gatctactagtggccaggtacTTTCACCTATGACGGCTTCC | T6SS1 *tssM* of *Leisingera* sp. ANG-M7 WT with overhangs (lowercase) to anneal to pEVS118 |
| AMS21_R | ggccctaggcgcgcctcgagTCAGCAGGTGTTCGTTGAAG | |
| AMS24_F | gatctactagtggccaggtaAGCAGATCTTTCCCGATGCT | T6SS2 *tssF* of *15eisinger asp*. ANG-M7 WT with overhangs (lowercase) to anneal to pEVS118 |
| AMS24_R | ctaggcgcgcctcgaggtacCGGGTGGTGTAATAAAGCGT | |
| AMS29_F | TGGTACTGGAGGACATCGAC | From transposon into RA26_RS00495 gene of ANG-M7 genome (Confirm insertion site from mutant pool sequencing) |
| AMS29_R | AAGTCAGCACGAACACGAAC | |
| AMS30_F | ACCGGATCCTCAGTTGTACC | From transposon into RA26_RS21550 gene of ANG-M7 genome (Confirm insertion site from mutant pool sequencing) |
| AMS30_R | CGAAAGCCTCTCTCCTCCAA | |
| AMS31_F | ACTTAACGGCTGACATGGGA | From transposon into RA26_RS05695 gene of ANG-M7 genome (Confirm insertion site from mutant pool sequencing) |
| AMS31_R | AAGTAATTCTGGGCGGCAAC | |
| AMS32_F | GACCGGTCAATGCCCTTTTC | From transposon into RA26_RS17765 gene of ANG-M7 genome (Confirm insertion site from mutant pool sequencing) |
| AMS32_R | AGGGATGTAACGCACTGAGA | |

**Table S4. RNA extraction and transcriptome statistics.**

| Sample | [RNA] ng/μl | $A_{260}/A_{280}$ | Number of raw reads | Number of trimmed reads |
| --- | --- | --- | --- | --- |
| M7 WT A | 339 | 1.18 | 44,946,260 | 42,812,931 |
| M7 WT B | 397.6 | 1.17 | 39,318,711 | 37,053,842 |
| M7 WT C | 374.9 | 1.19 | 39,261,920 | 37,125,565 |
| P24E3 A | 369.1 | 1.15 | 44,899,288 | 41,867,085 |
| P24E3 B | 358 | 1.18 | 40,230,888 | 38,334,036 |
| P24E3 C | 382.3 | 1.15 | 47,880,608 | 44,621,915 |
| P8F1 A | 362.1 | 1.15 | 42,935,771 | 40,282,370 |
| P8F1 B | 323.7 | 1.17 | 45,509,883 | 43,359,089 |
| P8F1 C | 346.7 | 1.17 | 40,764,988 | 38,836,185 |
| P40B12 A | 282.9 | 1.28 | 45,269,598 | 42,521,131 |
| P40B12 B | 327.8 | 1.18 | 43,951,492 | 41,111,071 |
| P40B12 C | 275.7 | 1.24 | 46,276,320 | 42,104,986 |

**Dataset S1 (separate file).** Significantly differentially expressed genes between *Leisingera* sp. ANG-M7 WT and the ANG-M7 transposon mutants P24E3, P08F1, and P40B12.
